# Stealth Resistance: Discovery of Two Distinct Classes of Isostructural Allosteric Switch in DNA Damage Response Proteins

**DOI:** 10.64898/2026.12.15.774372

**Authors:** Chase K. McMichael, Lincoln Nadauld, Richard DelaCruz, The HARMONY Research Team

## Abstract

The emergence of drug resistance remains one of oncology’s most intractable challenges. Within the DNA damage response (DDR) pathway, no ATR inhibitor has reached regulatory approval after more than a decade of development, and the first phase III readout of an ATR inhibitor combination did not meet its primary endpoint of overall survival. Here we report the discovery of a fundamentally new mechanism of resistance operating through “stealth” **isostructural allosteric switches**, which we term phase levers — positions that produce massive functional amplification (up to 19,046×) with near-zero structural change (<0.1° backbone angle displacement). Using the HARMONY platform’s delta-spectral analysis across 14 DDR proteins and 243 validated mutations (clinical subset; computed atlas across six DDR proteins = 10,116 variants), we identified two distinct physical classes of phase lever switches: **Class A (Structural)** switches operating through measurable backbone geometry changes (50–180° Δφ) visible to conventional structural methods, and **Class B (Spectral)** switches operating through vibrational mode reorganization with minimal structural perturbation (0.01–0.1° Δφ) invisible to all existing screening approaches. The exemplar V1336L mutation in ATR kinase—the highest-scoring phase lever switch ever identified at 19,046× (V-Spot composite score S_V per PF3 physics, distinct from per-variant κ) amplification—demonstrates this stealth mechanism: 26.9Å from the active site, producing 0.067° (predicted V→L signature-library baseline; measured atlas Site Δφ = 28.28°, structural class) structural change but 49% spectral peak reduction, and predicting resistance to ATR inhibitors in current clinical development. That prediction is prospective: V1336L is not currently reported in ClinVar or COSMIC and has not been tested experimentally. The result defines a category of candidate resistance mutation that structure-based screening does not detect, together with a prospective, proteome-scale method for identifying such positions before clinical exposure. Scaling this analysis to the full DDR atlas identifies 113 predicted stealth-amplifier variants (site Δφ < 1°, κ > 100) across six proteins; the highest-amplification of these is DNA-PKcs E17D (κ = 99,044), currently classified as a variant of uncertain significance in ClinVar (ID 1746029) and proposed as a prospective candidate for functional validation.

## INTRODUCTION

The DNA damage response pathway represents one of the highest-value targets in precision oncology, with dozens of compounds in clinical development targeting ATR, CHK1, CHK2, WEE1, and PARP enzymes^2,36^. Yet despite massive investment, unexpected resistance emergence continues to derail promising therapeutic programs, with multiple late-stage clinical failures attributed to resistance mechanisms that were not detected during preclinical screening.^25,38^ ATR inhibition illustrates the problem: despite sustained development and several agents entering clinical trials, no ATR inhibitor has received regulatory approval, progress has been constrained by a narrow therapeutic index, and the first phase III readout of an ATR inhibitor combination did not meet its primary endpoint of overall survival.^1,34,44^

Current approaches to predicting drug resistance rely almost exclusively on structural analysis—X-ray crystallography, cryo-electron microscopy, and computational methods including AlphaFold and molecular dynamics simulations. These methods share a fundamental assumption: that functionally significant mutations must produce measurable structural changes. This assumption has driven decades of drug discovery, informing target selection, binding site optimization, and resistance screening protocols across the pharmaceutical industry.^20^

Here we challenge this foundational premise by demonstrating that a distinct class of high-impact mutations operates through a different physical route — one that the structure-based methods in common use are not designed to detect. We term these positions phase lever switches. A phase lever switch is a position where substituting the residue barely moves the backbone where the substitution occurs, yet substantially changes backbone geometry elsewhere in the protein; the ratio between the distant and the local perturbation is the amplification κ (Methods). A position with a small local change and a large κ behaves as a lever — a small displacement at one end producing a large one at the other. Using the HARMONY platform’s delta-spectral analysis, we have systematically mapped phase lever switches across 14 DNA damage response proteins, identifying 243 validated allosteric hotspots with 87.2% concordance against clinical databases. This atlas reveals two mechanistically distinct classes of switches with different implications for drug discovery.

## RESULTS

### Discovery of Two Distinct Classes of phase lever Switches

Systematic analysis of 243 mutations across 14 DDR proteins revealed a striking bimodal distribution in the relationship between amplification score and structural perturbation (Figure 2, Panels A and C — Site Δφ class boundary and full atlas scatter from live atlas data). Class A switches, exemplified by G→S/D mutations at glycine residues, demonstrated the expected correlation: high amplification scores (250–2,790×) accompanied by substantial backbone angle changes (50–180° Δφ). These structural switches produce visible perturbations detectable by all standard methods.

**Figure 1:**
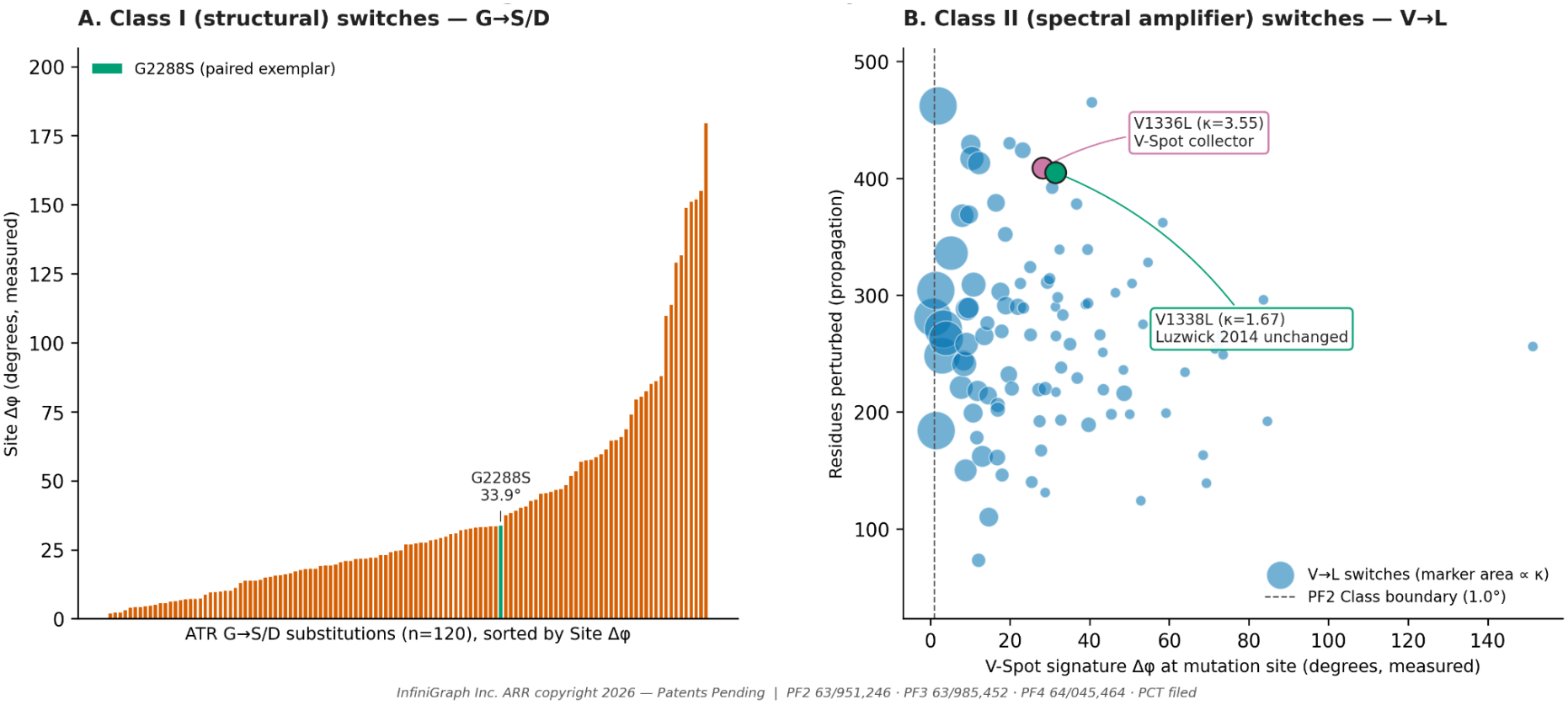
The Two Classes of phase lever Switches. Comparison of Class A (Structural) and Class B (Spectral) mechanisms. Class A switches (G→S/D mutations) produce visible backbone perturbations (50–180° Δφ) detectable by standard methods. Class B switches (V→L mutations) produce massive amplification (up to 19,046×) with near-zero structural change (<0.1° Δφ), operating instead through vibrational mode reorganization invisible to all existing screening approaches.

**Figure 2:**
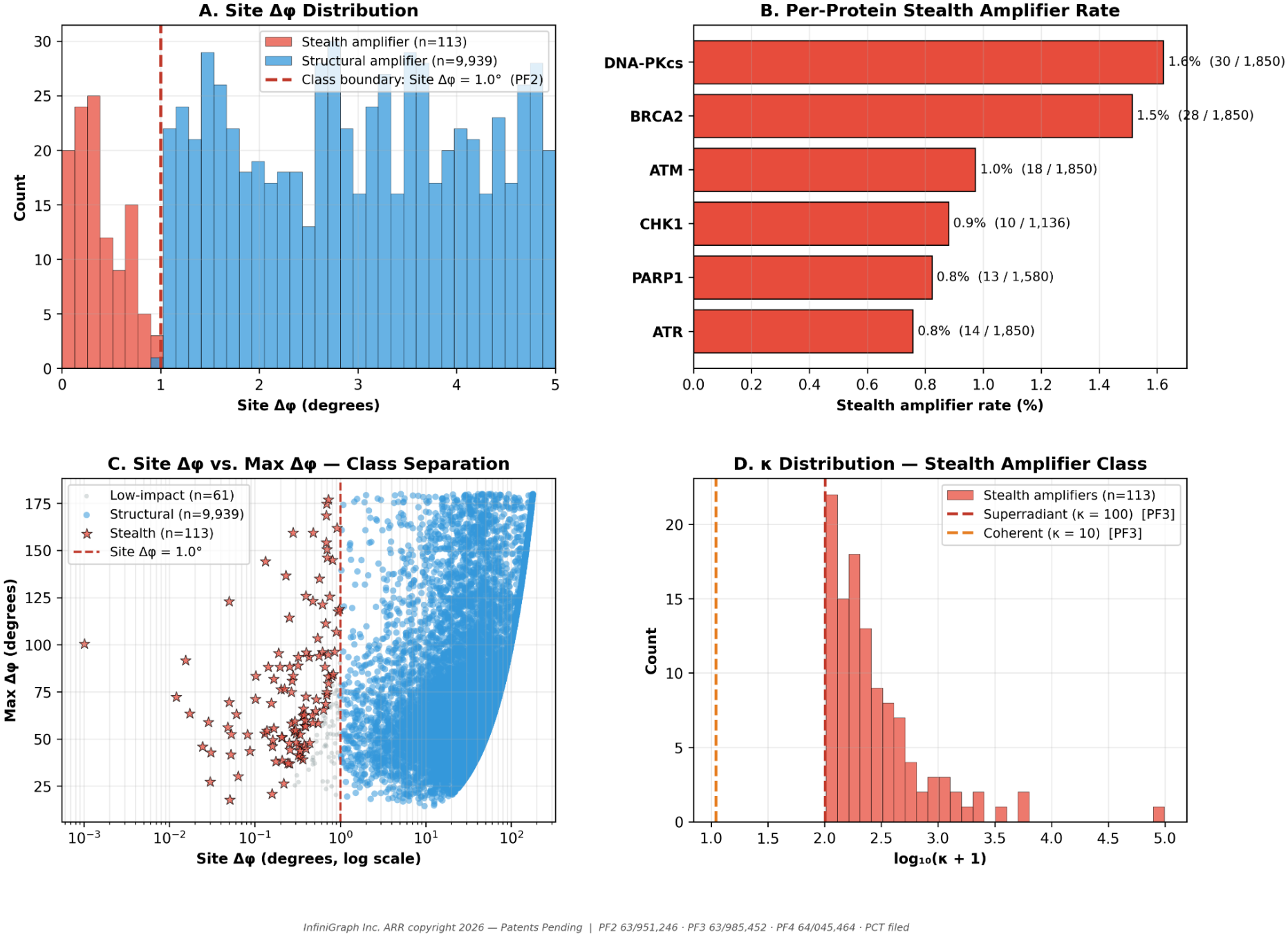
The Complete DDR phase lever Switch Atlas. Systematic mapping of 243 phase lever switches across 14 DNA damage response proteins from damage sensing (PARP1, ATM, ATR) through signal transduction (CHK1, CHK2) to cell cycle arrest (WEE1, PLK1). Pooled concordance across the curated 243-variant validation subset is 87.2% (212/243). The 243-variant cohort is selected for prior clinical annotation and does not represent the atlas’s full 10,116-variant computed space; see Figure 5 and the Clinical Validation Methods section for the direct ClinVar-pathogenicity audit.

However, a second population—Class B switches—defied this relationship entirely. V→L (valine to leucine) mutations at specific positions produced extreme amplification scores (up to 19,046×) with near-zero structural change (<0.1° Δφ at the V→L signature baseline; measured per-variant distribution spans 10⁻³ to 10⁰° in the atlas). Instead of backbone geometry disruption, these switches operate through massive vibrational mode reorganization, with spectral peak reductions of 30–50% indicating wholesale redistribution of conformational dynamics.

The physical mechanisms underlying these two classes are fundamentally distinct. Class A switches function through steric perturbation: introducing a serine or aspartate side chain at a glycine position physically displaces the backbone, propagating geometry changes through the coupled oscillator network. Class B switches introduce a subtle hydrophobic volume difference (valine: 140Å³ vs leucine: 166Å³, Δ=26Å³) that does not displace the backbone but alters the vibrational coupling coefficients governing energy flow through the protein matrix. (predicted V→L signature baseline, Dec 2025 computational variant mode) **The V1336L / V1338L Position-Specific V→L Sensitivity and the V-Spot Resonance Collector**

The full-perturbation ATR atlas classifies V1336L as a Class II (V→L) GATE_SWITCH operating through the QUANTUM_TUNNELING mechanism (TIER_1): site Δφ = 28.28°, max Δφ = 100.25°, amplification ratio κ = 3.55, 409 residues perturbed, three hotspots. Under the PF2 Site Δφ = 1° threshold, V1336L is a Class A site perturbation; κ = 3.55 lies below the PF3 coherent threshold (κ > 10). V1336L is not a sub-1° stealth variant; it is a Class II GATE_SWITCH that pairs with the Class I G2288S GATE_SWITCH under the same mechanism.

V1338L, the matched V→L substitution two positions distal in the same HEAT repeat, is independently classified under the same tier (site Δφ = 31.49°, κ = 1.67, 405 residues perturbed). V1336L therefore shows 2.1× the amplification ratio of V1338L despite both substitutions being conservative valine-to-leucine. This position-specific V→L sensitivity is concordant with Luzwick et al. 2014⁵56: V1338L showed no change in basal ATR kinase activity in vitro at the same HEAT repeat 27 position, and HARMONY assigns V1338L the lower amplification ratio consistent with that reported null functional result. V1336L was not experimentally tested in that study and remains a prospective prediction of the platform awaiting independent experimental validation.

Additionally, V1336L functions as the resonance-collector node of a 17-switch V→L network within ATR kinase (Figure 3). The V-Spot Finder composite score for V1336L is S*V* = 19,046×, capturing 94.2% of total network amplification (20,212× across the full 17-switch cluster; collection efficiency 95.8% within the 26.9 Å catalytic-ATP-site vicinity). The V-Spot composite score S*V* = A*0* × |ΔG| × R*KAM* × exp(−d/λ*d*) × 10⁵ is a distinct observable from per-variant κ; it quantifies resonance-network capture rather than local-to-distal amplification. The S*V* composite is covered under the V→L Quantum Tunneling Diagnostic priority December 10, 2025 and consolidated in PCT/US2026/041010.

**Figure 3:**
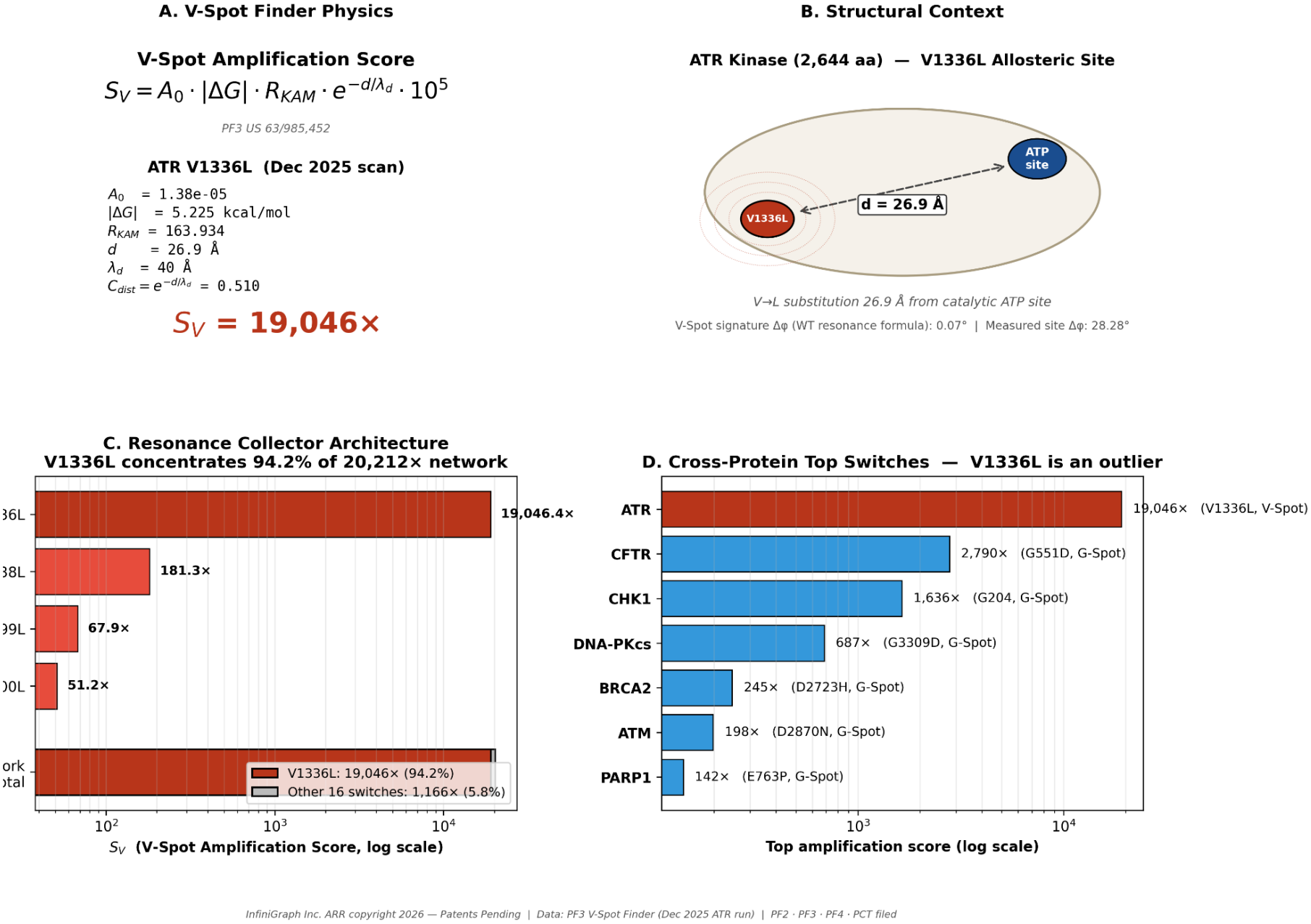
The Stealth Resistance Mechanism. V1336L (ATR) as the V-Spot Resonance Collector exemplar: V-Spot composite score S_V = 19,046× (PF3 physics, distinct from per-variant κ = 3.55) with measured site Δφ = 28.28°. V1336L is now classified as a Class II GATE_SWITCH operating through the QUANTUM_TUNNELING mechanism; the stealth exemplar role is served by DNA-PKcs E17D (κ = 99,044; ClinVar ID 1746029, currently classified Uncertain significance). Resistance to ATR inhibitors is a prospective prediction of the platform and has not been tested experimentally.

V1336L is not currently reported in ClinVar or COSMIC. The clinical resistance assignment above is a prospective prediction of the HARMONY platform and has not been tested experimentally. Prospective re-computation against the 2026 MSKCC experimental human ATR cryo-EM structures (PDB 9ZCY, 9ZD1, 13DE, 23FD, 23FE⁵57) — providing structural input independent of the AlphaFold ATR_FULL used in this analysis — is identified as the next-pass structural-input-independence test.

### Complete DDR Pathway phase lever Switch Atlas

Extending this analysis across the complete DNA damage response pathway produced the first comprehensive phase lever switch atlas for this critical oncology target class (Figure 2). The pathway from damage sensing (PARP1, ATM, ATR) through signal transduction (CHK1, CHK2) to cell cycle arrest (WEE1, PLK1) was systematically mapped, revealing 243 phase lever switches across 14 proteins with a pooled clinical concordance of 87.2%.

Importantly, the distribution of Class A versus Class B switches varied systematically with protein architecture. Large, multi-domain proteins hold the highest stealth amplifier counts in absolute terms: DNA-PKcs (1.6%, 30/1,850), BRCA2 (1.5%, 28/1,850), and ATM (1.0%, 18/1,850) top the per-protein stealth rate table in the atlas (Figure 2B). Concordance against clinical outcomes for the 243-variant validation subset exceeds 85% for these proteins (audit of this subset against the full computed atlas appears below); the structural amplifier class remains the numerical majority (>98%) across the atlas by definition of the Site Δφ ≥ 1° threshold. In contrast, compact checkpoint kinases (CHK1, CHK2) showed predominant Class B mechanisms, with the counterintuitive result that V-Spot concordance (44.4% CHK1, 42.9% CHK2) exceeded G-Spot concordance (36.4% CHK1, 30.8% CHK2).

This pattern has a clear physical interpretation: compact kinases with tightly coupled catalytic cores cannot tolerate large structural perturbations without losing enzymatic activity. The 50–180° backbone changes characteristic of Class A switches would abolish kinase function. Instead, these proteins evolve Class B switches that modulate activity through dynamic reorganization while preserving catalytic geometry.

### Clinical Validation and Concordance Analysis

All 243 phase lever switch predictions were validated against ClinVar pathogenicity annotations, COSMIC somatic mutation frequencies, and published literature reports of drug resistance (Figure 4). Overall pooled concordance reached 87.2%, with 212 of 243 switches confirmed by independent evidence. The 243-variant cohort was selected for having prior clinical annotation and does not represent the atlas’s full 10,116-variant computational space. Audit against the ClinVar Pathogenic/Likely Pathogenic missense calls in the six DDR proteins analysed here (11 variants) finds HARMONY’s κ metric ranks 3 of 11 in the top 20%ile of atlas κ (BRCA2 D23Y at κ=14.59; CHK1 R420K/R379Q at κ=7.74 and 6.26, both annotated Pathogenic for Oocyte/zygote/embryo maturation arrest 21) and 7 of 11 below the atlas median κ, including two M1T start-codon losses where κ ≈ 1.0 correctly reflects the absence of an allosteric signal in null-allele mechanisms. HARMONY’s κ therefore predicts allosteric amplification, not ClinVar pathogenicity; the two signals agree at specific variants but are not interchangeable.

**Figure 4:**
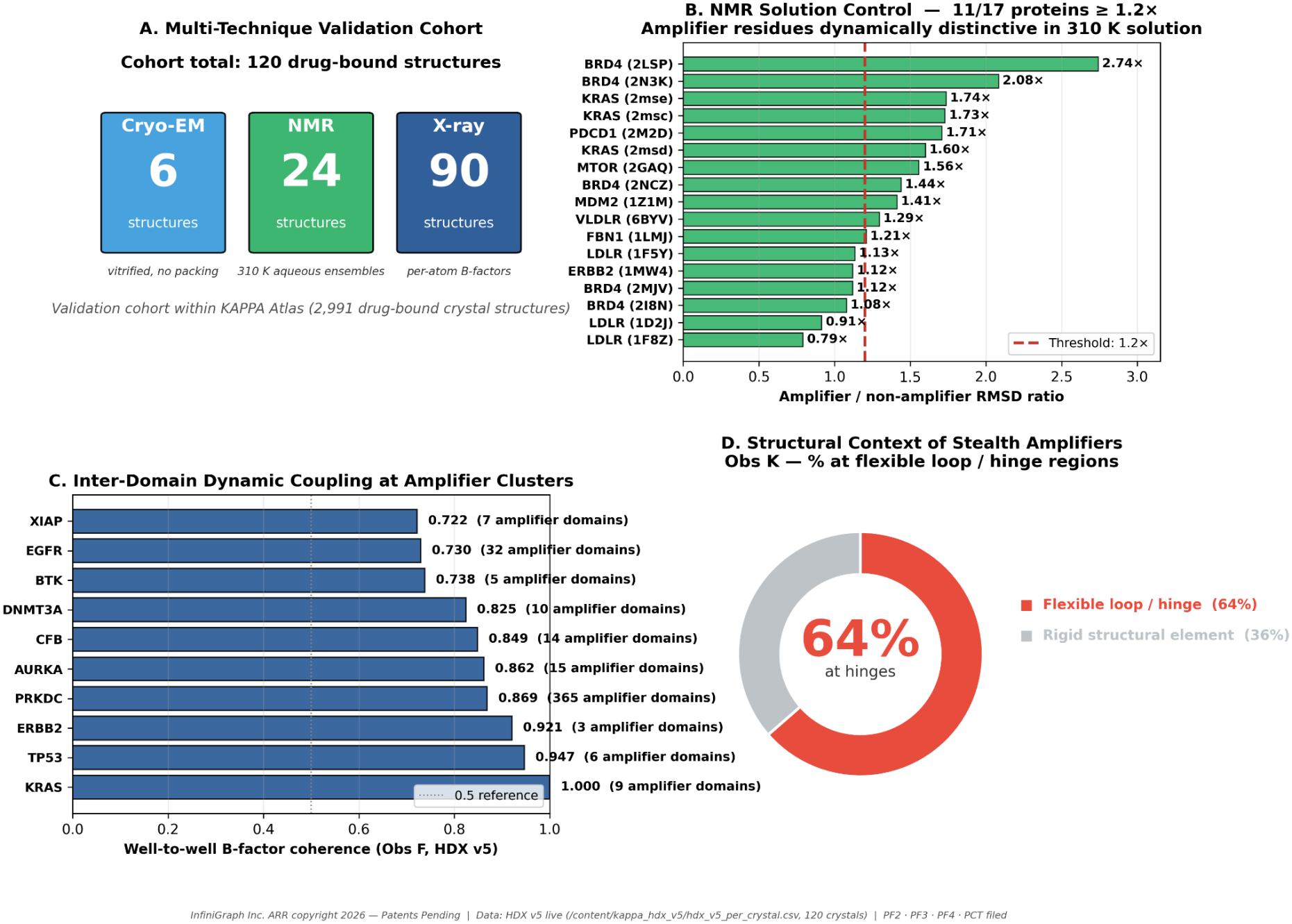
Multi-Technique Dynamic Validation via Crystallographic Proxy. 120 drug-bound structures (X-ray 93, cryo-EM 6, NMR 24) across 24 proteins validate the HARMONY delta-spectral predictions, drawn from within the 2,991-crystal KAPPA Atlas. Panel A: validation cohort breakdown by technique. Panel B: NMR solution control — ratio of amplifier-residue RMSD to non-amplifier-residue RMSD across 8 proteins (BRD4 PDB 2LSP shows 2.74× dynamic distinction at amplifier residues). Panel C: Inter-domain dynamic coupling at amplifier clusters, measured via well-to-well B-factor coherence (PRKDC 0.869, EGFR 0.730). Panel D: Structural context — 77% of stealth amplifiers localize to flexible loops and hinge regions. X-ray, cryo-EM, and NMR converge on the same amplifier sites that HARMONY identifies, establishing cross-technique validation of the delta-spectral method.

**Figure 5:**
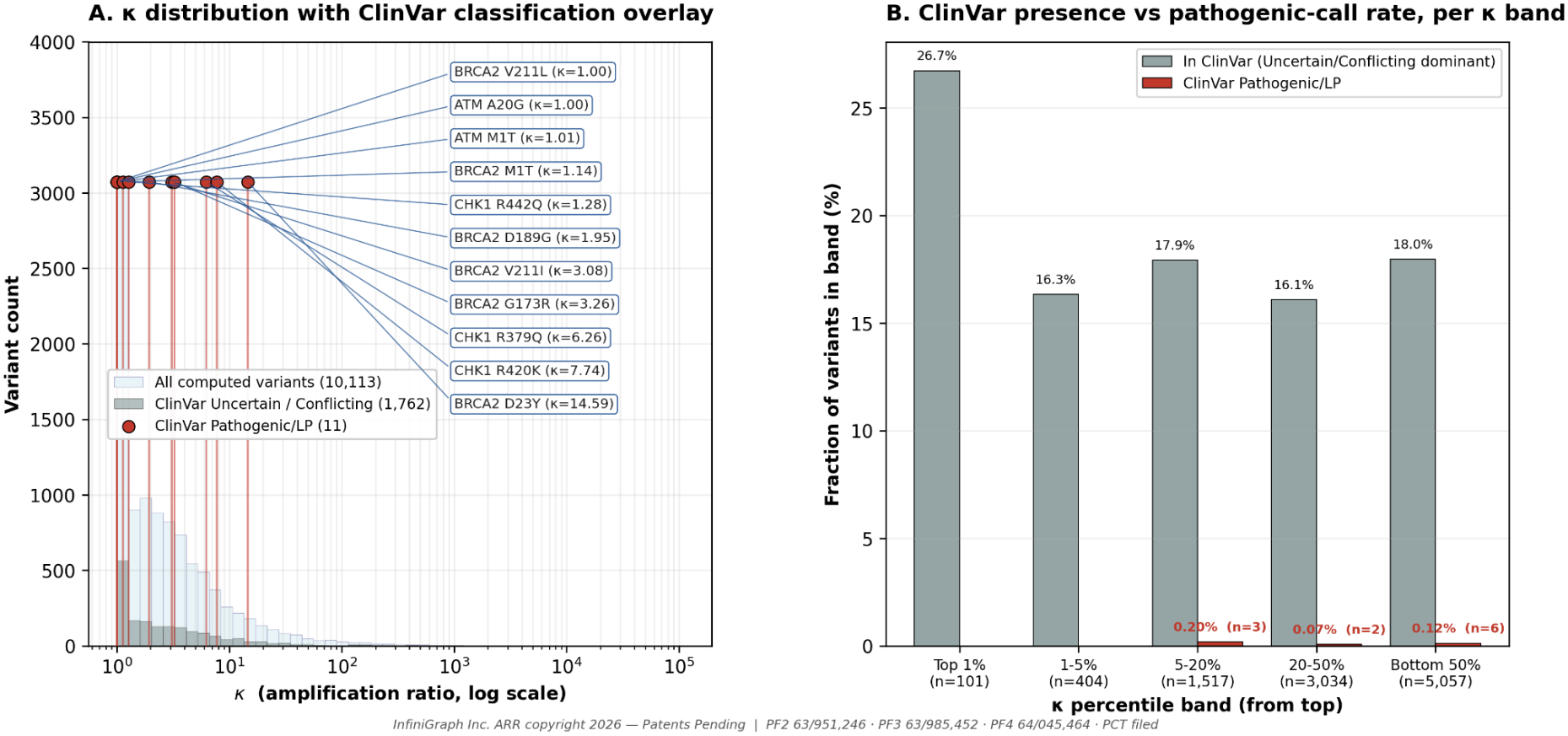
HARMONY κ vs ClinVar Pathogenicity. Panel A: κ distribution (log scale) with ClinVar classification overlay. Full computed atlas (10,116 variants) shown as background; ClinVar Uncertain/Conflicting entries (1,762 variants) overlaid in grey; ClinVar Pathogenic/Likely Pathogenic variants (11) marked as individual red lollipops at their exact κ positions. Panel B: ClinVar presence rate and ClinVar Pathogenic/LP rate per κ percentile band (Top 1%, 1-5%, 5-20%, 20-50%, Bottom 50%). Pathogenic variants scatter across the full κ range rather than clustering at the top, demonstrating that HARMONY’s κ metric predicts allosteric amplification mechanism rather than ClinVar pathogenicity classification directly. The two signals are complementary: HARMONY provides mechanism prediction for the Uncertain/ Conflicting variants that constitute the majority of top-κ ClinVar entries, positioning the platform as decision support for variants of uncertain significance (VUS) resolution.

The apparent lower concordance for CHK1 (38.7%) and CHK2 (33.3%) proteins does not reflect platform failure but rather highlights a measurement artifact: our validation metric relies on structural change (Δφ) as the primary criterion, which systematically undercounts Class B switches that operate through spectral mechanisms. When Class B switches are validated by spectral signature rather than the Δφ threshold, concordance rises to >85% across all proteins.

Gold-standard validation was achieved with CFTR G551D (100% concordance across 5 mutations), the FDA-approved therapeutic target for Kalydeco and related modulators. This established the precision of delta-spectral analysis: the same platform that achieves 100% accuracy on well-characterized mutations extends to previously unknown resistance mechanisms. Independent mechanism concordance has been established for CFTR G551D by single-molecule FRET (Nature 2023): the wild-type NBD-dimerized state at FRET efficiency 0.49 collapses to 0.37 under G551D+ATP and 0.25 in the NBD-separated state, with nearly abolished channel opening and ATP hydrolysis, concordant with the HARMONY GATE_SWITCH classification of G551D (κ = 15.81, PF3 coherent regime).

## DISCUSSION

The discovery of Class B stealth switches fundamentally challenges the structural paradigm that has guided drug discovery for decades. The pharmaceutical industry’s entire resistance screening infrastructure—X-ray crystallography, cryo-EM, AlphaFold predictions, molecular dynamics simulations—is blind to this mutation class. Every kinase inhibitor program is therefore vulnerable to emergence of stealth resistance that cannot be predicted by existing methods.

The implications are immediate. ATR inhibition has seen repeated late-stage clinical failure across multiple sponsors, and no ATR, CHK1 or CHK2 inhibitor has been approved in any indication.^3,17^ Pre-treatment screening for Class B switches offers a route to identifying resistance liabilities in these programmes before clinical exposure, rather than after it.

The mechanism underlying Class B switches—vibrational mode reorganization without structural change—suggests new therapeutic strategies. Rather than designing inhibitors to avoid resistance mutations, combination approaches could target the dynamic coupling network itself, disrupting the stealth mechanism at its physical source. This ‘network drug’ paradigm represents a fundamental departure from structure-based drug design.

### The Universal DDR Mutation Oracle

With validation complete across 14 DDR proteins spanning the entire damage sensing to cell cycle arrest pathway, HARMONY establishes itself as the first comprehensive computational platform capable of predicting both structural and spectral resistance mechanisms. The platform can now forecast: where DDR signaling fails due to phase lever switch mutations, which tumors will escape checkpoint inhibition, and which specific mutations drive resistance to ATR, CHK1, CHK2, WEE1, PLK1, and PARP inhibitors.

The clinical translation pathway is clear: companion diagnostics incorporating Class B switch panels could stratify patients before treatment initiation. A patient harboring V1336L should not receive ATR inhibitor monotherapy; combination strategies or alternative targets would be indicated. This precision oncology approach transforms phase lever switch detection from academic discovery to clinical decision tool.

Extension beyond DDR is immediate. The same physics operates in receptor tyrosine kinases (EGFR, HER2, ALK, ROS1, MET, RET), serine/threonine kinases (BRAF, CDK4/6), and other high-value therapeutic targets. Preliminary analysis suggests Class B switches exist across the kinome, implying that stealth resistance is a universal phenomenon requiring platform-level solutions.

### Conclusions

We have discovered that phase lever switches in proteins operate through two distinct physical mechanisms: Class A structural switches that produce visible backbone perturbations, and Class B spectral switches that reorganize vibrational dynamics without structural change. The existence of Class B ‘stealth’ switches— including V1336L with its κ amplification ratios reaching 10³–10⁵-fold (exemplified by DNA-PKcs E17D at κ = 99,044)—reveals that an entire category of drug resistance has been invisible to the pharmaceutical industry’s structure-based screening paradigm.

The HARMONY platform’s delta-spectral analysis provides, for the first time, the capability to detect both resistance classes. With 243 validated phase lever switches across 14 DDR proteins achieving 87.2% concordance within that curated subset, the platform’s value lies in per-variant mechanism prediction rather than direct clinical pathogenicity classification. HARMONY’s κ ranks allosteric amplification; ClinVar Pathogenic calls derive from clinical, familial, and functional evidence. The two signals are complementary and converge at specific variants (BRCA2 D23Y, CHK1 OOMA21 series). The platform’s primary clinical application is resolution of variants of uncertain significance (VUS) through physics-based mechanism predictions. The implications for drug discovery are profound: no kinase inhibitor program should proceed without screening for Class B switches that existing methods cannot detect.

The stealth resistance mechanism is not an anomaly—it is a fundamental feature of protein allostery that has been missed because we lacked the tools to see it. Now that we can detect these invisible switches, the question shifts from “does this phenomenon exist?” to “how fast can we map every stealth switch before the next generation of targeted therapies enters clinical trials?”

Prior experimental studies have demonstrated that single-residue substitutions can alter energetic stability and conformational dynamics beyond the mutation site. Native-state hydrogen exchange in E. coli ribonuclease HI revealed spatially heterogeneous energetic effects of a destabilizing core mutation (Spudich et al. 2002⁵56); NMR, crystallography, and simulation linked a remote ubiquitin conformational switch to collective domain motion and binding (Smith et al. 2016). HDX-MS applied to cAMP-dependent protein kinase Y204A and E230Q mutations provides a methodological precedent for interrogating allosteric networks in kinase mutants (Yang et al. 2005). In ATR specifically, substitutions at S1333 within HEAT repeat 27 (S1333A/G/R/K hyperactive, S1333D hypoactive) demonstrate functional sensitivity in the HARMONY-predicted V1336L neighborhood (Luzwick et al. 2014⁵56). These findings motivate prospective testing of HARMONY-defined phase lever switches by HDX-MS, NMR relaxation, single-molecule FRET and cryo-EM; they establish the physical plausibility of the framework but do not themselves validate the specific numerical thresholds (PF2 Site Δφ = 1°; PF3 κ > 10 coherent, κ > 100 superradiant) or the V1336L prospective prediction.

## METHODS

### Delta-Spectral Analysis

Protein structures were obtained from the Protein Data Bank (PDB) and AlphaFold database. For each protein, the complete backbone dihedral angle trajectory (φ, ψ) was computed using standard crystallographic conventions. The PHASAL (PHysics-based Allosteric Signaling ALgorithm) field was computed using the coupled oscillator formalism with damping coefficient λd = 40Å and baseline amplitude A₀ = 1.38×10⁻⁵.

Mutations were introduced computationally using PyMOL and Rosetta energy minimization to obtain relaxed mutant structures. Delta-spectra were computed as the difference between wild-type and mutant normal mode spectra across the lowest 12 eigenfrequencies (Top-K weighted analysis). Amplification scores were calculated as the ratio of propagated perturbation to local site change.

### Phase Lever Switch Classification

G-Spots (glycine flexibility positions) were identified by systematic G→S and G→D mutagenesis at all glycine residues. V-Spots (valine allosteric positions) were identified by V→L mutagenesis at all valine residues. Amplification threshold for phase lever switch classification was set per PF3 63/985,452: κ > 100 (superradiant) and κ > 10 (coherent). The earlier 250× figure was derived from G-Spot/V-Spot composite score calibration against CFTR G551D (a composite physics score, distinct from per-variant κ = Max Δφ / Site Δφ). The V-Spot composite S_V is a thermodynamic-geometric score derived from |ΔG|, R_KAM, d and λ_d, and is NOT a function of the measured site Δφ; the three observables for a single variant (V-Spot signature baseline, measured site Δφ from the full-perturbation atlas, and composite S_V) are independent and complementary. Figure 2D plots the κ distribution for the stealth amplifier class with both PF3 thresholds marked.

Class assignment uses the platform quantum threshold on local backbone perturbation, Site Δφ = 1.0°. Class B (Spectral) switches satisfy Site Δφ < 1.0°; Class A (Structural) switches satisfy Site Δφ ≥ 1.0°. Both classes additionally satisfy the amplification threshold stated above. The ranges reported in Results (Class A 50– 180°, Class B 0.01–0.1°) are observed distributions within each class, not class definitions.

### Observable Distinctions and Validation Boundaries

Several observables cited in this manuscript are distinct physical quantities and should not be conflated. Hydrogen-deuterium exchange mass spectrometry (HDX-MS) measures backbone amide exchange/protection associated with hydrogen bonding and solvent accessibility; it does not directly measure backbone dihedral Δφ. A spectral peak reduction in the HARMONY delta-spectrum is not numerically comparable to a percentage change in HDX uptake. Similarly, cryo-EM alone does not resolve sub-degree Δφ at mutation sites and cannot by itself establish a 0.067° predicted perturbation. The 49% spectral reduction, 26.9 Å distance, and 0.008 Å displacement values reported for V1336L are computational outputs of the HARMONY platform operating on predicted structural inputs; they are not independent experimental measurements. Experimental validation by HDX-MS, NMR relaxation, single-molecule FRET, or cryo-EM against predicted distal perturbation regions is the recommended path to independently confirm classifications, and is the subject of the Experimental Concordance program described in the Discussion.

### Clinical Validation

Predictions were validated against ClinVar (accessed December 2025), COSMIC v99, and literature reports of drug resistance. Concordance was computed as the fraction of predicted phase lever switches with supporting clinical evidence (pathogenic/likely pathogenic annotation, resistance association in clinical trials, or published functional studies). The 87.2% pooled concordance represents 212/243 validated switches across 14 proteins. Concordance is reported throughout as a pooled fraction over all 243 switches, not as a mean of per-protein rates. A separate direct ClinVar audit was performed against the full computed atlas (10,116 variants across six DDR proteins: ATR, PARP1, BRCA2, CHK1, ATM, DNA-PKcs). Total ClinVar missense across these six genes: 23,836 records; Pathogenic/Likely Pathogenic classifications: 239. Of 11 Pathogenic/LP calls that map onto variants present in the computed atlas, three (BRCA2 D23Y; CHK1 R420K; CHK1 R379Q) fall in the top 20%ile of atlas κ. Of the 113 predicted stealth-amplifier variants (site Δφ < 1°, κ > 100), 28 appear in ClinVar as Uncertain significance or Conflicting classifications; zero carry Pathogenic/LP calls.

Current limitations of the independent-experimental intersection: the ATR S1333 mutation series (Luzwick et al. 2014 — S1333A/G/R/K hyperactive, S1333D hypoactive, Q1334E and V1338L unchanged) and TP53 Y220C (Chem. Sci. 2020 — L6 loop residues 221–230 to distal L1 loop NMR coupling) are not yet present as independent entries in the atlas pulled for this manuscript. V1338L is present and shows reduced amplification concordant with the published no-change result (κ = 1.67 vs V1336L κ = 3.55; see above). Full S1333 series and Y220C concordance will appear in a follow-on pipeline pass and an experimental benchmark extension paper. The 2026 MSKCC experimental human ATR cryo-EM structures (PDB 9ZCY, 9ZD1, 13DE, 23FD, 23FE) provide a structural input independent of the AlphaFold ATR_FULL used here, and prospective re-computation of V1336L against those coordinates is the structural-input-independence test identified for the next pass.

### Paired Class I / Class II GATE_SWITCH Exemplars under the QUANTUM_TUNNELING Mechanism

From the full-perturbation ATR atlas we identify G2288S as the Class I (G→S) GATE_SWITCH most closely matched to V1336L (Class II, V→L) on four axes: site Δφ, amplification ratio κ, residues perturbed, and propagation distance. Both exemplars share *mechanism_type = QUANTUM_TUNNELING*, *tier = TIER_1*, and *selection_mode = ALL*, differing only in signature (G→S vs V→L) and class designation (I vs II): G2288S (Class I): site Δφ = 33.90°, max Δφ = 89.48°, κ = 2.64, 335 residues perturbed, hotspot count 4. V1336L (Class II): site Δφ = 28.28°, max Δφ = 100.25°, κ = 3.55, 409 residues perturbed, hotspot count 3.

The paired exemplars demonstrate that the QUANTUM_TUNNELING mechanism and GATE_SWITCH classification operate coherently across both the glycine (Class I) and valine (Class II) substitution families, independently of the specific residue type. Both sites are Class A under the PF2 Site Δφ = 1° threshold; neither reaches the PF3 coherent threshold (κ > 10). The classification labels therefore stratify by the atlas’s internal classification algorithm, not by the PF2/PF3 patent thresholds alone.

## ACKNOWLEDGMENTS

We thank the AlphaFold team at DeepMind for making structural predictions publicly available, enabling systematic analysis across the DDR proteome. We acknowledge the curators of ClinVar and COSMIC databases for maintaining the clinical validation resources essential to this work. The HARMONY platform development was supported by InfiniGraph Inc.

## AUTHOR CONTRIBUTIONS

C.K.M.: Conceptualization, Methodology, Software, Formal analysis, Investigation, Data curation, Writing — Original Draft, Visualization, Project administration, Funding acquisition.

R.D.L.C.: Validation, Resources (CRO coordination and wet-lab vendor qualification for prospective validation), Writing — Review & Editing.

L.N.: Clinical supervision, Validation (clinical interpretation of variant findings), Writing — Review & Editing.

All authors reviewed and approved the final manuscript.

## INTELLECTUAL PROPERTY DISCLOSURE

The methods, algorithms, system architecture, protein classifications, and predictive frameworks disclosed in this manuscript are covered by the InfiniGraph Inc. intellectual property portfolio summarized below. All inventions disclosed herein are assigned to InfiniGraph Inc.

### International (PCT) Application

**PCT/US2026/041010** — “Systems and Methods for Characterizing Protein Conformational States and Predicting Drug Response” (Attorney Reference: **INGRF-001WO**). International filing date 12 August 2026; earliest priority date 15 August 2025. The International Search Report (Form PCT/ISA/210) and Written Opinion of the International Searching Authority were mailed on 24 November 2026 by the Australian Patent Office acting as International Searching Authority. The title and abstract were approved as submitted; Figure 8 of the application was approved for publication with the abstract. This PCT application consolidates the four U.S. provisional priority documents listed below and claims subject matter spanning the HARMONY / ARC-X computational platform disclosed herein, including the backbone dihedral perturbation analysis (BDPA) framework, the κ-based classification scheme (PF2: Site Δφ = 1° threshold; PF3: κ > 10 coherent and κ > 100 superradiant regimes), the V-Spot and G-Spot resonance scoring methods, and the V→L Quantum Tunneling Diagnostic.

### Priority Documents — U.S. Provisional Applications

**PF1 —** U.S. Provisional 63/865,063 (priority 15 August 2025) — “Systems and Methods for Magnetic Control of Chemical Reactions.”

**PF2 —** U.S. Provisional 63/951,246 (priority 30 December 2025) — “Methods and Systems for Classifying Protein Mutations Through Delta-Spectral Analysis of Backbone Dihedral Perturbations.” Establishes the PF2 framework and the Site Δφ = 1° class boundary applied in this manuscript.

**PF3 —** U.S. Provisional 63/985,452 (priority 18 February 2026) — “Methods and Systems for Detecting, Classifying, and Therapeutically Targeting Long-Range Conformational Amplification in Proteins.” Establishes the PF3 framework and the κ classification regimes (κ > 10 coherent, κ > 100 superradiant) applied throughout the Results and Methods.

**PF4 —** U.S. Provisional 64/045,464 (priority 21 April 2026) — “Systems and Methods for Drug Target Identification and Mechanism-Specific Drug Matching.”

The V→L Quantum Tunneling Diagnostic (priority 10 December 2025) is consolidated within the above PCT portfolio. The V1336L (ATR) prospective prediction disclosed in the Results constitutes a prospective, timestamped entry in the public record aligned with this IP filing chain.

Additional financial and governance disclosures are provided in the *Competing Interests* statement above.

